# Integrative Transcriptomic Meta-Analysis, Co-Expression Network Modeling, and Machine Learning Identify Core Drivers and Biomarkers in Triple-Negative Breast Cancer

**DOI:** 10.64898/2026.12.15.773273

**Authors:** Sara Salesi, Tara Adellrastgoo, Elahe Tavakol, Alexander Skupin, Zahra Nayeri, Patrick May, Vahid Shariati

## Abstract

**Background:** Triple-negative breast cancer (TNBC) is an aggressive and heterogeneous breast cancer (BC) subtype, lacking hormone receptors and HER2 amplification, leading to limited targeted treatment options and poor prognosis. We aimed to elucidate the molecular drivers of TNBC progression and define high-priority candidates for prognostic biomarker development and therapeutic targeting.

**Methods:** We performed a meta-analysis integrating transcriptomic data from 1,639 TNBC and normal breast tissue samples across 14 independent cohorts retrieved from the European Nucleotide Archive, Gene Expression Omnibus and The Cancer Genome Atlas (TCGA). Differential expression was assessed per dataset using DESeq2 and limma-voom within the edgeR framework, and evidence was combined using Fisher’s method and a random-effects model. The resulting meta-genes were subjected to pathway enrichment, protein-protein interaction network and Markov cluster analysis, weighted gene co-expression network analysis (WGCNA) with reciprocal module preservation testing in tumor and normal networks, univariate Cox and Kaplan-Meier overall survival analysis in TCGA-TNBC, and Random Forest classification with 5-fold cross-validation and external validation.

**Results:** The meta-analysis identified 2,101 differentially expressed genes (1,204 downregulated and 897 upregulated), enriched in pathways regulating cell cycle progression, DNA repair, extracellular matrix remodeling, immune modulation, and metabolic reprogramming. Network and co-expression analyses revealed that TNBC arises through malignant repurposing of conserved transcriptional modules linking proliferative, immune, stromal, and metabolic programs, with all tumor modules retaining structural counterparts in normal breast tissue. Survival analysis pinpointed concordant meta-genes significantly associated with outcome, with EIF4EBP1 and TMEM132A the strongest risk-associated genes and LIFR (HR = 0.32) and APOD the most protective. A Random Forest classifier trained on the meta-gene expression matrix achieved 99.0% accuracy and an ROC-AUC of 0.998, and a compact subset (ANLN, DEPDC1, DLGAP5, PTTG1, KNL1, MMP1, RRM2) sufficed for robust classification, validated in independent external cohorts.

**Conclusions:** These findings provide a systems-level description of the TNBC molecular architecture, indicating that this subtype reflects the reconfiguration of pre-existing normal breast tissue programs rather than the emergence of a fundamentally new biology, and offering potential prognostic biomarkers and therapeutic targets to inform precision drug discovery strategies for this challenging breast cancer subtype.

**Trial registration:** Not applicable.

## 1. Background

BC is classified into four main subtypes based on the immunohistochemical expression of hormone receptors: estrogen receptor-positive (ER+), progesterone receptor-positive (PR+), human epidermal growth factor receptor 2-positive (HER2+), and Triple-Negative Breast Cancer (TNBC)(1). Approximately 20% of all breast cancer (BC) cases are classified as TNBC, a subtype that is more frequently diagnosed in women under 40 years of age and is particularly prevalent among African American women. TNBC is characterized by a high proliferation rate, frequent alterations in DNA repair genes, and increased genomic instability(2). Clinically, TNBC is notable for its aggressiveness, early relapse, and a higher likelihood of being diagnosed at advanced stages. The mortality rate for TNBC patients within three months of recurrence is as high as 75%, underscoring its status as the most aggressive BC subtype(3).

TNBC is defined by the absence of ER, PR, and HER2 expression. Notably, approximately 80% of BCs associated with BRCA1 and BRCA2 mutations are classified as TNBC(1). Due to its unique molecular profile, TNBC does not respond to hormonal or HER2-targeted therapies that are effective in other BC subtypes. Standard treatment options for TNBC include chemotherapy, surgery, and radiation therapy, with chemotherapy serving as the primary treatment due to its ability to target rapidly cancer cells. However, chemotherapy is often accompanied by significant side effects and the recurrency rate of patient after this treatment is significantly high(4). Ongoing research is focused on developing novel treatment targets for TNBC that exploit specific molecular pathways involved in TNBC progression(5).

TNBC as a heterogenous disease with various molecular subtypes has different molecular characters. Basal-like 1 (BL1) driven by PI3K/AKT/mTOR activation and genomic instability, basal-like 2 (BL2) associated with Wnt/β-catenin signaling, immunomodulatory subtype (IMS) characterized by immune checkpoint pathway activation and PD-L1/CTLA-4 expression, and some other subtypes like claudin-low, marked by EMT drivers SNAI1, TWIST1, and Vimentin conferring enhanced invasiveness(6).

RNA sequencing (RNA-seq) has significantly advanced the discovery of novel biomarkers in cancer research by enabling comprehensive profiling of gene expression in TNBC tumors(7). However, individual RNA-seq studies are often limited by small sample sizes and technical variability, which can compromise reproducibility and lead to conflicting results(8). Meta-analysis addresses these challenges by integrating data from multiple studies, thereby increasing statistical power and enabling the identification of robust, reproducible gene expression signatures(9). In this study, we performed a large-scale integrative transcriptomic meta-analysis by systematically combining multiple independent TNBC cohorts and corresponding normal breast tissue datasets.

Machine learning (ML) based classification using a Random Forest model is helpful to identify a compact gene expression signature capable of accurately distinguishing cancer from normal tissue. ML-based systems are designed to replicate complex cognitive learning processes by continuously improving through experience. Through this training process, they develop the capacity to identify patterns and generate predictions autonomously, without explicit programming, drawing instead on insights derived from extensive datasets(10).

## 2. Methods

### Data preparation

Raw transcriptomic datasets and associated publications related to TNBC were systematically identified through multiple public databases, including the European Nucleotide Archive (ENA), Gene Expression Omnibus (GEO) (RRID:SCR_005012)(11), The Cancer Genome Atlas (TCGA)(12), and PubMed(RRID:SCR_004846). For projects from ENA, titles and abstracts were screened to ensure relevance, with inclusion restricted to studies performed on human primary TNBC tissue using Illumina sequencing platforms with paired-end library layouts. To complement database screening, a structured literature review was conducted in PubMed using a combination of predefined keywords, including “TNBC,” “Triple-Negative Breast Cancer,” “RNA-sequencing,” “transcriptome analysis,” “key genes in TNBC,” “meta-genes in TNBC,” and “TNBC biomarkers.” Relevant publications were cross-referenced with sequencing projects to avoid redundancy and to maximize dataset coverage. Following rigorous filtering, only studies meeting the following criteria were retained: (i) female TNBC samples, (ii) minimum sample size >6, and (iii) raw data availability. Seventeen datasets fulfilled these criteria, including six RNA-sequencing projects, eleven microarray cohorts, and TCGA library. Among the RNA-seq projects, five were initially considered for downstream analysis, since one project was excluded during quality assessment. Consequently, the final dataset included five RNA-sequencing cohorts, eight GEO microarray datasets, and TCGA, representing a total of 1,639 TNBC samples which subsequently integrated and subjected to meta-analysis (Table 1).

**Table 1.** Experiment’s information contributed to the meta-analysis.

|  | Study Accession | Data source | Sample N. | Method | Tissue Type | Country |
|---|---|---|---|---|---|---|
| 1 | PRJNA486023 | ENA | 448 | RNA-seq | Cancerous vs. normal | China |
| 2 | PRJEB47208 | ENA | 59 | RNA-seq | Cancerous vs. normal | China |
| 3 | PRJNA975550 | ENA | 52 | RNA-seq | Cancerous vs. normal | UK |
| 4 | PRJNA227137 | ENA | 6 | RNA-seq | Cancerous vs. normal | USA |
| 5 | PRJNA450481 | ENA | 6 | RNA-seq | Cancerous vs. normal | China |
| 6 | GSE113865 | GEO | 6 | Microarray | Cancerous vs. normal | Korea |
| 7 | GSE36295 | GEO | 50 | Microarray | Cancerous vs. normal | Saudi Arabia |
| 8 | GSE37751 | GEO | 108 | Microarray | Cancerous vs. normal | UK |
| 9 | GSE38959 | GEO | 47 | Microarray | Cancerous vs. normal | Japan |
| 10 | GSE45827 | GEO | 155 | Microarray | Cancerous vs. normal | France |
| 11 | GSE57297 | GEO | 32 | Microarray | Cancerous vs. normal | USA |
| 12 | GSE65194 | GEO | 178 | Microarray | Cancerous vs. normal | France |
| 13 | GSE76250 | GEO | 198 | Microarray | Cancerous vs. normal | China |
| 14 | TCGA | TCGA | 294 | RNA-seq | Cancerous vs. normal | - |
|  | Total | Multi-source | 1639 | Transcriptome data | Cancerous vs. normal | international |

### Data filtering

The quality of the raw Illumina RNA-seq reads was assessed using FastQC (Java software v0.12.1) (RRID:SCR_014583)(13). Trimming of the raw reads was performed with Trimmomatic (Java software v0.39) (RRID:SCR_011848)(14) to remove adaptors, ambiguous nucleotides, low-quality reads (<20), and short length reads (<50) across all experiments. The efficiency of the trimming process was verified by re-assessing the quality of the edited reads using FastQC after each trimming step. Data from some projects were subsequently excluded as they failed to meet the established quality criteria.

The sample sources were from China, UK, USA, France, Korea, Saudi Arabia, and Japan (Figure 1).

**Figure 1.**
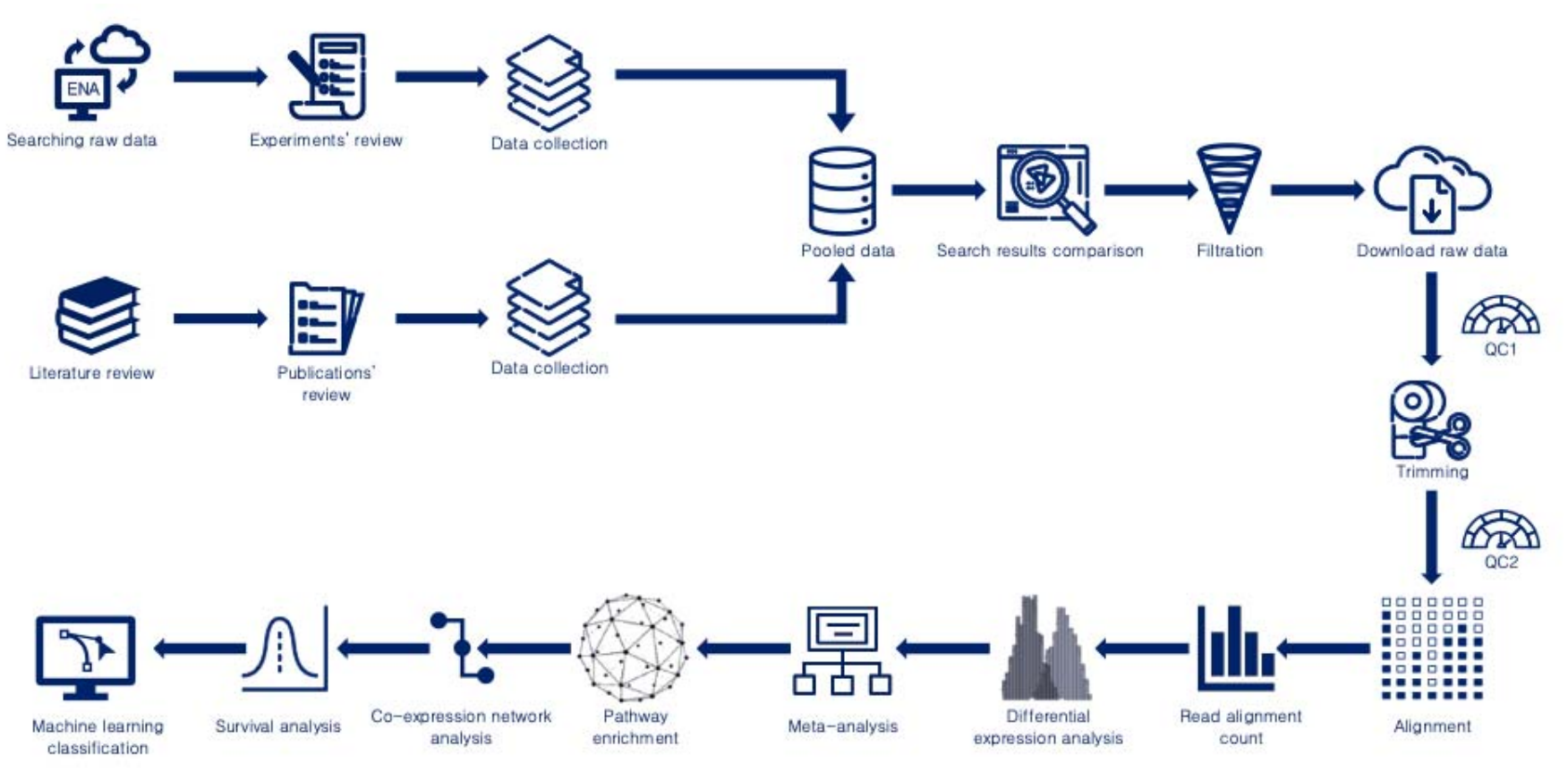
Steps of the Meta-analysis for identification of key genes and their pathways related to TNBC. systematic pipeline was applied, beginning with raw data search and literature review, followed by experiment selection, data collection, and cross-comparison of search results. After filtration, raw sequencing data were downloaded, quality-checked, and trimmed prior to alignment. Read counts were generated and subjected to differential expression analysis. Subsequently, meta-analysis, pathway enrichment, and survival analysis as well as ML classification were performed, enabling the identification of key genes, pathways, and molecular mechanisms associated with TNBC.

### Data mapping

The quality-filtered RNA-seq reads were first aligned to the human reference genome build 38 (GRCh38) using the splice-aware aligner HISAT2 (RNA-seq aligner (C++)) (15), which enables efficient mapping of reads across exon-exon junctions. Following alignment, the SAMtools (file processing (C)) (RRID:SCR_002105) (16) was employed to convert the alignment files from SAM(RRID:SCR_012093) to BAM format, and to sort the mapped reads according to their genomic coordinates. Quality control metrics, including mapping rates and duplication levels, were also evaluated at this stage.

Subsequently, transcript quantification was performed using the python HTSeq-count package (RRID:SCR_011867)(17), which assigns uniquely mapped reads to annotated genomic features (e.g., exons) based on the GENCODE/Ensembl gene annotation(18), thereby generating a raw read count matrix for each experiment. To facilitate cross-sample comparisons, the aggregated read count matrix was imported into the R environment, where normalization and differential expression analysis were conducted using established DESeq2 (RRID:SCR_015687) (19).

### Identification of differentially expressed genes

To identify differentially expressed genes (DEGs) between TNBC and normal breast tissues within each dataset, differential expression analysis was performed using established statistical frameworks implemented in R. For RNA-seq data, DESeq2 and the limma-voom (a differentially expression pipeline based on R) (20) within the edgeR (RRID:SCR_012802) (21) framework were applied, depending on data type and experimental design. Raw read counts were modeled using generalized linear models, and normalization factors were estimated to account for library size and compositional biases. P-values obtained from each model were adjusted for multiple testing using the Benjamini-Hochberg false discovery rate (FDR) correction(22), and genes with an adjusted p-value < 0.05 were considered statistically significant. To improve robustness, genes with low expression levels or insufficient variance across samples were filtered out prior to differential analysis using independent filtering strategies implemented in the respective packages. Only genes showing a consistent direction of differential expression (either upregulated or downregulated) across all included studies were retained to ensure reliability and cross-study generalizability.

### Meta-analysis

A comprehensive meta-analysis was performed to integrate and synthesize findings from independent RNA-seq experiments, thereby improving statistical power and minimizing study-specific biases. For this purpose, the MetaRNA-Seq R package (RRID:SCR_000056) (23) was employed. Specifically, Fisher’s method was applied to aggregate raw p-values corresponding to differentially expressed genes (DEGs) from individual studies. To ensure analytical rigor and to reduce noise from low-abundance transcripts, genes with fewer than ten read counts across the included studies were excluded from downstream analysis prior to meta-integration. Histograms of raw p-values were examined for each dataset to verify the assumption of uniform p-value distribution under the null hypothesis, which was satisfied for all studies and is required for valid downstream meta-analysis.

### Functional enrichment and network analysis

To elucidate the biological functions and pathways associated with the differentially expressed genes (DEGs), enrichment analysis, pathway analysis, network analysis. Protein sequences of DEGs were subjected to pathway enrichment analysis to systematically evaluate their involvement in key cellular processes, and significant pathways were then prioritized for further investigation.

High-priority candidates were defined as genes that (i) appeared consistently across multiple enriched pathways, (ii) occupied central positions in protein-protein interaction and co-expression networks, and (iii) showed significant associations with patient survival. Additional weight was given to genes repeatedly identified across differential expression, network clustering, and ML-based feature selection layers.

### Weighted gene co-expression network analysis

Weighted gene co-expression network analysis (WGCNA)(24) was used to identify modules of highly correlated genes and to characterize transcriptions in TNBC and matched normal breast tissue. Meta-genes from the integrative transcriptomic meta-analysis were used as input for WGCNA using R package WGCNA (v1.72-5)(25). The expression matrix was restricted to protein-coding genes, and low-variance genes were removed to reduce noise. Expression values were log^2^-transformed and variance-stabilized, and outlier samples were excluded based on hierarchical clustering using Euclidean distance and sample-sample Pearson correlation(26).

Signed co-expression networks were constructed separately for TNBC and normal samples to preserve correlation directionality. The soft-thresholding power (β) was selected using the scale-free topology criterion (R^2^ > 0.85). Pearson correlation matrices were transformed into adjacency matrices using a signed power function and subsequently converted into topological overlap matrices (TOMs). Gene modules were identified by hierarchical clustering of TOM-based dissimilarity (1-TOM) using average linkage and the dynamic tree-cut algorithm, with a minimum module size of 30 genes and a merge threshold of 0.25. Module eigengenes were calculated as the first principal component of each module and correlated with tumor status and clinical variables to assess module-trait relationships(27). Module preservation was assessed using normal and TNBC networks as reciprocal reference-test pairs within the WGCNA framework. Preservation of tumor modules (blue, brown, yellow, turquoise, and green) was evaluated in the normal network, and preservation of normal modules (blue, brown, green, red, turquoise, and yellow) was evaluated in the TNBC network using the modulePreservation function. Permutation-based statistics (Zsummary and medianRank) were used to classify modules as non-preserved, moderately preserved, or strongly preserved. Inter-module relationships were examined using eigengene adjacency heatmaps, and a Sankey diagram was generated to visualize module membership transitions between normal and tumor networks. Shared hub genes were defined as genes present in both networks with high intra-modular connectivity (kME > 0.8), and a hub-gene co-expression network was constructed by retaining edges with absolute correlation ≥ 0.15(28). Functional annotation of modules was performed using EnrichR (RRID:SCR_001575). Pathway over-representation was assessed using Fisher’s exact test with Benjamini-Hochberg correction, applying an FDR threshold of < 0.05. Network visualization and hub-gene highlighting were performed in Cytoscape (v3.9.1), network visualization Java desktop application (RRID:SCR_003032), and heatmaps and plots were generated in R using ggplot2 (RRID:SCR_014601) and ComplexHeatmap (RRID:SCR_017270) (Supplementary T2, T3)(29).

### Survival analysis

Transcriptomic and clinical data for breast invasive carcinoma (BRCA) were obtained from TCGA using the TCGAbiolinks R package(30). In BRCA samples, 192 TNBC samples were identified based on molecular annotations from a previous study. These samples were confirmed as TNBC based on negativity for estrogen receptor (ER), progesterone receptor (PR), and HER2 expression. STAR count (RRID:SCR_004463) data were normalized using the Trimmed Mean of M-values (TMM) method in the EdgeR package (21), followed by log2-transformation for downstream analysis. Genes with very low counts were filtered out prior to normalization using EdgeR’s default to reduce noise and improve statistical power. Sample quality was assessed via Uniform Manifold Approximation and Projection (UMAP), a Python library umap-learn (31), and a total of eight outlier samples were excluded based on distance from the central embedding. Following outlier removal, 184 TNBC samples were retained for all downstream survival analyses. For each gene, patients were stratified into high and low expression groups using the median expression value as a cutoff. Overall survival (OS) was used as the clinical endpoint, with survival time and vital status extracted from TCGA clinical metadata. Univariate Cox proportional hazards regression was performed using the survival package to estimate hazard ratios (HRs), with statistical significance set at p < 0.05. Kaplan-Meier survival curves and log-rank tests were generated using the survminer package to visualize differences in OS between expression-defined groups in R.

### Survival-informed pathway enrichment analysis

Genes were selected based on a hazard ratio (HR) > 1 and Cox proportional hazards p-value < 0.05, indicating association with poor OS in TNBC. Enrichment analysis was conducted using EnrichR (functional enrichment analysis web tool), focusing on the Hallmark(32) gene set collection to capture core oncogenic processes. Statistical significance was assessed using Fisher’s exact test, and multiple testing correction was applied using the Benjamini-Hochberg method. Enriched pathways were ranked based on adjusted p-values and combined scores, and representative genes contributing to each pathway were extracted for downstream interpretation.

### Machine learning-based feature selection and classification using Random Forest

To identify transcriptomic features with strong discriminatory power between TNBC and normal samples, a supervised ML approach was applied using a Random Forest classifier (scikit-learn python library). Input features consisted of expression values of selected genes derived from prior differential expression and survival analyses. The model was trained on a balanced dataset and optimized using internal cross-validation. Feature importance was assessed based on mean decrease in impurity, and representative decision trees were extracted to visualize key decision rules. Model performance was evaluated using accuracy, precision, recall, F1-score, and ROC-AUC metrics. External validation was performed across four independent TNBC datasets to assess generalizability and robustness(33).

## 3. Results

### Meta-analysis

Using a combined Fisher’s test and REM meta-analysis, 2,101 differentially expressed genes (DEGs) were identified, including 1,204 downregulated and 897 upregulated genes. 1,952 of these, were classified as protein-coding genes, that 68 of them are consistently detected in every dataset (present across all studies), representing high confidence core meta-signature of TNBC. Statistical analysis showed CXCL10 (average fold change ∼4.01) as the most upregulated, whereas ADH1B (average fold change ∼-4.8) was the most downregulated gene, reflecting their strong differential expression in TNBC (Figure 2C; Table 2). To assess the distribution and overlap of DEGs across datasets, an Upset plot was generated (Supplementary F1). Comparative analysis revealed that 93 DEGs (genes shared across at least two independent datasets, distinct from 68 genes detected in all datasets) were consistently identified across multiple datasets, suggesting they represent robust and reproducible TNBC-associated genes.

**Figure 2.** Network visualization and integrative transcriptomic analysis of DEGs in TNBC. (A) Up regulated and down regulated genes identified by different tests and the ratio count of coding genes to all genes in the study (B) Cytoscape (v3.9.1) network of differentially expressed genes (DEGs), with downregulated genes in blue and upregulated in pink. (C) Top 50 most significantly dysregulated genes per group, prioritized by connectivity. (D) Top 10 hub genes, with node size reflecting connectivity; this core network reveals tightly interconnected genes central to TNBC biology, including cell cycle regulation, proliferation, and metastasis, with strong potential as prognostic biomarkers and therapeutic targets. (E) Recurrently dysregulated genes identified across multiple RNA-seq and microarray TNBC cohorts, each detected in ≥2 independent datasets; bar height indicates fold change or relative significance, with FOXM1, DLGAP5, and BIRC5 among the most frequent, highlighting conserved molecular targets from the integrative analysis. (F) Meta-genes from TNBC transcriptomic meta-analysis clustered via the MCL algorithm and annotated by Hallmark pathway enrichment, grouped into seven categories: Tumor Proliferation, Invasion and Metastasis, Metabolism, Immune and Inflammation, Hormonal regulations, Genome instability cell death regulation. (G) Cluster size reflects biological weight, with larger clusters, particularly tumor proliferation and immune regulation, underscoring their dominant contribution to TNBC progression.

**Table 2.** Top differentially expressed genes in TNBC identified by integrative meta-analysis.

| Gene | Avg. Fold Change | Expression | Biological Function and role in TNBC |
|---|---|---|---|
| CXCL10 | 4.01 | Up regulated | Tumor microenvironment / immune evasion |
| FOXM1 | 3.87 | Up regulated | Cell cycle transcriptional master regulator |
| BIRC5 | 3.72 | Up regulated | Anti-apoptosis / spindle checkpoint |
| DEPDC1 | 3.65 | Up regulated | Mitotic regulation / spindle assembly |
| KIF14 | 3.58 | Up regulated | Kinesin motor / cytokinesis |
| ANLN | 3.52 | Up regulated | Cytokinesis / actin ring |
| CDK1 | 3.49 | Up regulated | Cell cycle kinase (G2/M transition) |
| TOP2A | 3.44 | Up regulated | DNA topoisomerase / proliferation |
| CCNB1 | 3.38 | Up regulated | Cyclin B1 / G2-M progression |
| MMP1 | 3.31 | Up regulated | ECM remodeling / invasion |
| ADH1B | -4.80 | Down regulated | Alcohol metabolism / lipid homeostasis |
| ESR1 | -4.12 | Down regulated | Estrogen receptor / hormone signaling |
| FOXA1 | -3.95 | Down regulated | Pioneer TF / ER-driven transcription |
| ACTA2 | -3.78 | Down regulated | Smooth muscle actin / epithelial integrity |
| LIFR | -3.65 | Down regulated | JAK-STAT cytokine receptor / EMT suppressor |
| ACACB | -3.51 | Down regulated | Fatty acid oxidation checkpoint / lipid metabolism |
| GSTM1 | -3.44 | Down regulated | Glutathione transferase / detoxification |
| GPX3 | -3.38 | Down regulated | Antioxidant / apoptosis regulation |
| APOD | -3.22 | Down regulated | Lipid transport / tumor microenvironment |
| ADH1A | -3.15 | Down regulated | Alcohol/retinol metabolism |

### Pathway enrichment analysis

Following the identification of differentially expressed genes, pathway enrichment analysis revealed several significant signaling cascades associated with TNBC, as identified through KEGG^42^, Hallmark, and Reactome databases(34). In KEGG, 27 pathways were enriched in upregulated genes, while 38 were associated with downregulated genes. Hallmark analysis showed 25 upregulated and 21 downregulated pathways, and Reactome displayed the most extensive enrichment, with 303 pathways linked to upregulated genes and 218 to downregulated genes. The upregulated genes were primarily linked to pathways involved in cell proliferation, genomic instability, DNA repair, immune evasion, and metabolic reprogramming. Conversely, the downregulated genes were associated with impaired cell differentiation, loss of hormonal signaling, and reduced tissue homeostasis, with additional links to hormonal regulation migration (Supplementary T1). Together, these findings demonstrate that TNBC is defined by coordinated transcriptional reprogramming (Figure 2D; Supplementary F2).

### Network analysis

The STRING plug-in in Cytoscape(35), with a high-confidence interaction threshold of 0.7, was employed to interrogate both upregulated and downregulated protein-coding meta-genes, thereby restricting the analysis to experimentally supported or strongly predicted interactions. This procedure resulted in a densely connected network comprising 1,355 nodes and 10,088 edges, reflecting extensive functional interdependencies among the meta-genes and suggesting that TNBC progression is governed by highly interconnected molecular circuits rather than isolated gene alterations.

To investigate the internal organization of this network, Markov Cluster (MCL) clustering was applied using the Clustermaker2 plug-in with an inflation parameter of 3(14,36). Through this approach, 65 clusters containing more than five nodes each were obtained, indicating a pronounced modular architecture in which groups of meta-genes likely cooperate within shared pathways or biological processes.

For functional interpretation of these clusters, enrichment analysis was performed using the Hallmark gene set database, which aggregates non-redundant gene signatures representing core oncogenic and stress-response pathways(16). Based on the predominant enriched Hallmark terms, the clusters were categorized into five overarching biological groups: tumor growth, invasion and metastasis, metabolism, immune and inflammation, and hormonal and stress response. The tumor proliferation group contained the largest and most densely connected cluster, underscoring the centrality of proliferative and cell-cycle-related programs within the overall TNBC network. To further prioritize key regulators within this framework, network topology was assessed, and some meta-genes were identified as hub genes according to degree centrality criteria. This observation emphasizes that, pervasive dysregulation of genes governing cell-cycle and proliferative control represents a fundamental driver of cancer development and progression (Figures 2 and 3).

**Figure 3.** Multidimensional Visualization of Differentially Expressed Genes and PPI network, co-expression module architecture, preservation, and survival analysis in normal breast tissue and TNBC. (A-left and up) Upregulated genes, with expression intensity shown as radial bars, highlighting dominant transcriptomic alterations in TNBC. (A right and up) Downregulated genes displayed similarly, indicating suppression of key regulatory pathways. (A left and down) Functional enrichment analysis of differentially expressed genes (DEGs) revealed significant clustering within canonical biological processes, with co-regulated gene modules delineated by color-coded network partitioning. Pathway-level annotation demonstrated a predominant enrichment of DEGs in the epithelial-mesenchymal transition (EMT) pathways (A right and down) Reconstruction of the functional interaction network across gene sets and their associated pathways exposed a complex regulatory architecture characterized by extensive crosstalk and shared mechanistic roles among co-enriched terms. Notably, gene ontology modules associated with tumor cell proliferation exhibited the highest degree of connectivity and the greatest contribution to the overall DEG pathway landscape, implicating aberrant proliferative signaling as a central driver of the observed transcriptional reprogramming. (B) The Sankey diagram shows gene transitions between normal and tumor modules. (C) Tumor module-trait correlation heatmap (Pearson r with p-values; green means positive, purple is negative) links co-expression modules to molecular traits, revealing coordinated transcriptional programs associated with specific TNBC characteristics. (D) Asymmetric correlation heatmaps of tumor hub genes show tight co-expression among mitotic regulators (BUB1, KIF4A, TOP2A), immune hubs (CD53, CD86, CTSS, PLEK), and stromal-metabolic genes (SLIT3, LIPE). All tumor modules fall in the preserved range, with turquoise and blue showing the strongest conservation; the modules heatmap highlights the strongest positive correlations between turquoise and yellow tumor modules. (E) Heatmaps of normal hub genes reveal tightly co-expressed mitotic (brown), lipid-vascular (blue), epithelial (turquoise), stromal (yellow), cytoskeletal (red), and immune (green) modules. Normal modules projected onto the tumor network remain highly connected, indicating TNBC restructures rather than replaces pre-existing transcriptional circuitry; turquoise-yellow correlations are strongest in normal samples as well. (F) WGCNA identified normal- and tumor-specific modules with hub-gene co-expression networks. Nodes are colored by module, scaled by average fold change, and bordered red/blue for up/downregulation. Shared hub genes (e.g., PLEK, CD86, CTSS, BUB1, KIF4A, TOP2A) remain highly connected in both networks but shift modules between normal and tumor tissue, reflecting rewired proliferative, immune, metabolic, and stromal programs. ERG (tumor turquoise) and AP151 (normal red) are identified as transcription factors.

### Co-expression network analysis

Weighted gene co-expression network analysis (WGCNA) (Langfelder and Horvath, 2008) was applied separately to TNBC and normal samples of TCGA-BRCA samples using filtered meta-genes to identify modules of highly co-expressed genes. In total, 11co-expression modules were identified across normal and tumor co-expression networks (five in tumor, six in normal tissue).

In the normal breast tissue co-expression network, six distinct modules were identified, each showing strong within-module correlations consistent with coordinated transcriptional programs (Figure 3F). In the TNBC co-expression network, five tumor-specific modules were identified with a more polarized organization and denser intra-modular connectivity (Figure 3F). Comparison of normal and tumor networks highlights the emergence of specialized proliferative, immune, metabolic, stromal, and chromatin pathways in TNBC (Figure 3F).

A hub-gene co-expression network was constructed using a correlation cut-off of 0.15 (Figure 3A). Several hub genes were shared between normal and tumor networks but reassigned to different modules, retaining high centrality while shifting from homeostatic roles in normal tissue to proliferative, immune, metabolic, or stromal functions in TNBC.

The eigengene correlation heatmap (Figure 3E) revealed a hierarchical organization among tumor modules. The proliferative blue module showed strong negative correlations with both lipid-metabolic and stromal-angiogenic modules, whereas the turquoise and yellow modules were strongly positively correlated, defining a co-activated stromal-metabolic axis. In contrast, the normal breast tissue hub-gene correlation matrix showed highly coherent module-specific blocks with stronger cross-module connectivity, particularly between lipid-stromal and epithelial-immune pathways. This pattern reflects a more integrated and homeostatic coordination of proliferative, metabolic, structural, epithelial, and immune processes in non-malignant tissue (Figure 3C).

Module transitions between normal and tumor networks were visualized using a Sankey diagram (Figure 3B). The normal cell-cycle module consolidated into the tumor proliferative module, the immune module preserved its identity under tumor-specific regulation, and the normal stromal and metabolic modules were redistributed into tumor stromal-angiogenic and lipid-metabolic programs.

Also, module-trait correlation analysis revealed significant associations between specific co-expression modules and key clinical characteristics of TNBC, including tumor grade, proliferative index, and immune infiltration score, supporting the functional relationship of the identified transcriptional programs (Figure 3D).

Furthermore, Module preservation analysis using WGCNA demonstrated that all tumor-derived modules were moderately to strongly preserved when projected onto normal tissue, with Zsummary and medianRank statistics indicating conserved network architecture. The stromal-angiogenic module showed the strongest preservation, then lipid-metabolic and immune modules, suggesting that these tumor programs are largely derived from pre-existing homeostatic circuits. Proliferative and chromatin-associated modules also showed moderate preservation, indicating amplification and reconfiguration rather than de novo formation.

As a result, when normal tissue modules were mapped onto the TNBC network, all of them were still present in the tumor. Interestingly, Sankey diagram and heatmap analyses showed that some genes that belonged to normal homeostatic modules shifted into proliferative, immune, or stromal modules in TNBC.

### Survival analysis

Meta-genes with discordant expression-survival relationships were excluded from interpretation. A total of 39 concordant meta-genes met the significance threshold (Cox regression, p < 0.05). Among these, 15 upregulated genes were associated with reduced OS, including EIF4EBP1 (HR = 3.51), TMEM132A (HR = 3.48), SDS (HR = 3.46), and PGK1 (HR = 3.20) ranking among the strongest predictors of poor prognosis. EIF4EBP1 showed the highest hazard ratio (HR = 3.51), consistent with its role as a key mTOR effector regulating translational activity and conferring therapeutic resistance in TNBC(37,38). PGK1, a glycolytic enzyme, supports metabolic reprogramming and tumor survival under hypoxic conditions, a hallmark of aggressive TNBC(39). In this meta-analysis, MUCL1 was consistently upregulated across TNBC datasets and was identified as a significant predictor of poor OS (HR = 2.37), confirming its relevance as a prognostic marker in hormone-independent BC subtypes(40).

Conversely, 24 downregulated meta-genes demonstrated significant protective associations, where reduced expression correlated with higher mortality. Notable examples include GRAMD1C (HR = 0.46), MYBPC1 (HR = 0.44), SERPINA11 (HR = 0.43), and APOD (HR = 0.40). LIFR (HR = 0.32), a cytokine receptor frequently silenced in aggressive BC, also emerged as a favorable prognostic marker. Notably, ACACB, a key regulator of fatty acid oxidation, was found to be significantly downregulated in TNBC in this meta-analysis, and its reduced expression was associated with worse OS (HR < 1).

Kaplan-Meier survival analysis was performed to assess the prognostic relevance of hub genes identified across the co-expression modules (Figure 4B) Several hub genes showed statistically significant associations with patient survival (p < 0.05), where high expression was linked to either favorable or adverse outcomes depending on the module of origin.

**Figure 4.**
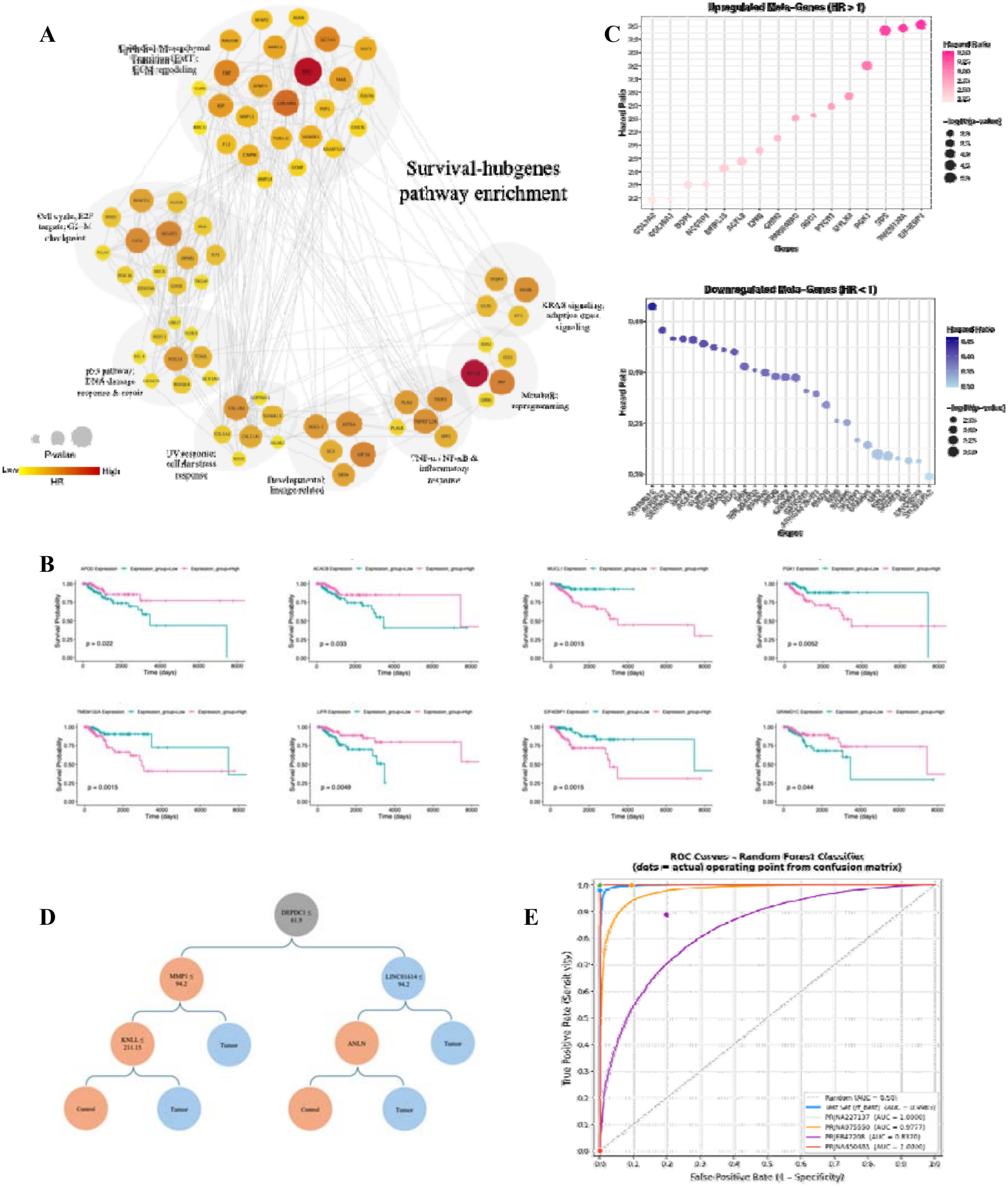
Prognostic landscape and ML-based classification of concordant meta-genes in TNBC. (A) Prognostic hub genes from survival analysis, colored by hazard ratio (yellow to red) and sized by Cox p-value, clustered into enriched pathways including EMT/ECM remodeling, cell-cycle control, DNA damage response, inflammatory and KRAS signaling, stress response, and metabolic reprogramming, highlighting coordinated pathways associated with poor TNBC outcome. (B) Kaplan-Meier curves for eight concordant meta-genes from the integrative TNBC meta-analysis. High expression of EIF4EBP1, PGK1, TMEM132A, and MUCL1 associates with reduced OS, whereas low expression of LIFR, ACACB, APOD, and GRAMD1C correlates with poor OS, consistent with their downregulation-associated worse prognosis. Survival differences were assessed by univariate Cox regression (p < 0.05); time is in months. (C) Bubble plots summarizing HR and significance for upregulated (HR > 1) and downregulated (HR < 1) survival hub-genes; bubble position indicates HR, size reflects -log10(p-value), and color encodes HR magnitude, together revealing a prognostic dichotomy between proliferative-metabolic activation and loss of tumor-suppressive and metabolic-regulatory pathways. (D) Representative decision tree from the Random Forest classifier showing how expression thresholds of key genes (DEPDC1, MMP1, LINC01614, ANLN) discriminate TNBC from controls; internal nodes indicate split criteria, and terminal nodes show predicted class labels (blue, tumor; orange, control). (E) ROC curves for the Random Forest classifier on the test set and four independent external validation cohorts, parameterized by empirically reported AUC; filled dots indicate operating points from the confusion matrix. The test set (blue, AUC = 0.998), PRJNA227137 (green, AUC = 1.0), and PRJNA975550 (orange, AUC = 0.978) show strong performance; PRJEB47208 (purple, AUC = 0.837) shows moderate discrimination consistent with greater cohort heterogeneity; PRJNA450481 (red, AUC = 1.0) comprised only five samples and should be interpreted with caution.

The Bobble plots were performed with separated survival hub-genes into two groups (Figure 4C); those whose high expression is linked to worse survival (HR > 1), and those whose reduced expression is associated with poorer outcomes (HR < 1).

### Pathway enrichment analysis for survival hub genes

Enrichment analysis of the full set of prognostic hub genes revealed strong present of pathways related to tumor invasion, cell-cycle progression, and stromal remodeling. The most significantly enriched hallmark was Epithelial-Mesenchymal Transition (EMT) (adjusted p = 4.0 × 10⁻¹¹), driven by genes such as COL1A1, COL11A1, COL5A2, VCAN, FAP, POSTN, MMP14, and SDC1, highlighting extracellular matrix reorganization and invasive behavior. Proliferation-associated pathways were also prominent, including E2F Targets and G2-M Checkpoint, enriched for mitotic regulators such as PLK1, AURKB, NUSAP1, CENPM, and CKS2. Collectively, these pathways define a coordinated transcriptional program linking uncontrolled proliferation with stromal activation and invasive potential in aggressive TNBC (Figure 4A; Supplementary T4). When enrichment analysis was restricted to upregulated prognostic hub genes, a distinct yet complementary set of hallmarks emerged. Significant enrichment was observed for p53 pathway, Estrogen Response Late, Myogenesis, and KRAS Signaling Up (adjusted p ≈ 0.04), with recurrent involvement of FOS, SDC1, RRAD, and HSPB8. Notably, EMT remained detectable but with reduced gene representation, primarily involving COL1A2 and SDC1. These results suggest that upregulated prognostic hubs preferentially capture adaptive stress-response, inflammatory, and signaling pathways rather than the full structural and cell-cycle machinery observed in the complete hub-gene set (Figure 4; Supplementary T4).

### Machine learning-driven classification and identification of key genes in TNBC

The Random Forest classifier, trained on the meta-gene expression matrix and optimized through 5-fold cross-validation with systematic hyperparameter tuning of n_estimators, max_depth, max_features, and min_samples_split, achieved a good performance on the training dataset, with an accuracy of 99.0%, an F1-score of 0.99, and an ROC-AUC of 0.998. The ROC curves further illustrate this discriminative power (figure 4E). Feature importance analysis and inspection of representative decision trees revealed a small subset of genes driving classification decisions, including LINC01614, ANLN, MMP1, DEPDC1, and KNL1.

Perfect classification was achieved in PRJNA227137 (ROC-AUC = 1.0), whose curve traces the axes exactly, while PRJNA975550 retained strong discriminative performance (ROC-AUC = 0.978), with its curve closely following the test set trajectory before a modest decline at intermediate thresholds. PRJEB47208, the largest and most heterogeneous external cohort, yielded an ROC-AUC of 0.837. The reduced performance in PRJNA450481 reflected cohort size limitations and class imbalance rather than loss of feature relevance and should be interpreted with caution given the very small sample size.

Starting from the root node, ANLN serves as the primary splitting gene, with subsequent branches further resolved by additional hub genes including DEPDC1 and KNL1.

Importantly, several genes prioritized by the ML analysis overlapped with candidates identified through survival analysis and network-based approaches, including ANLN, DEPDC1, DLGAP5, PTTG1, KNL1, MMP1, and RRM2. Overall, the concordance between ML-derived features and prognostic and network hub genes supports the robustness of the integrative framework and highlights a core set of biologically meaningful markers that distinguish tumor from control states in TNBC (Supplementary T5).

## 4. Discussion

WGCNA module preservation analysis showed that all five tumor co-expression modules have structural counterparts in normal breast tissue, suggesting that TNBC emerges from the systematic rewiring of pre-existing tissue programs rather than the activation of new pathways.

The most dominant and reproducible transcriptional feature of TNBC across all 14 cohorts was the coordinated overexpression of mitotic regulators. FOXM1 (avg. fold change ∼3.87) anchors this program as a master G2/M transcription factor that directly activates BIRC5, CDK1, CCNB1, ANLN, KIF14, and DEPDC1 through PLK1-mediated phosphorylation. The fact that the same genes emerge independently from each of these analytical layers is what makes them compelling rather than incidental findings(41,42).

At the structural level, the checkpoint deregulation is built from two interlocking mechanisms. First, concurrent upregulation of cyclins CCNA2, CCNB1/2, CCNE1/2 combined with downregulation of the CDK inhibitor CDKN1C creates a permissive environment for unrestrained CDK1 activity; this is further reinforced by CDKN3, a phosphatase that sustains CDK1 through a feedforward loop(43). Second, mitotic kinases PLK1, AURKA/B, TTK, and NEK2, together with spindle assembly checkpoint components BUB1, BUB1B, and CDC20, form a regulatory hub whose activity is compounded by downregulation of the checkpoint antagonist USP44, allowing premature anaphase onset and contributing to the chromosomal instability that characterizes TNBC(44). Supporting S-phase entry, MetaCore analysis independently highlighted DNA replication initiation as a top enriched pathway, with MCM2-10, ORC1/6, and GINS complex subunits among the contributing genes(45). Kinetochore integrity genes CENPA, CENPE, CENPF, SKA1/3, and HJURP, along with Fanconi Anemia pathway components (FANCA/B/D2/I), further stabilize centromere assembly and homologous recombination under the replicative stress this program generates(46).

BIRC5 is expressed in 45–90% of TNBC tumors, with high expression cutting median survival from 85.8 to 31.2 months and driving resistance to chemotherapy and radiotherapy by suppressing the intrinsic apoptotic pathway(47). KIF14 knockdown sensitizes TNBC cells to docetaxel, and its high expression independently predicts poor prognosis(48). DEPDC1 amplifies both FOXM1 and PI3K/AKT/mTOR signaling in TNBC cells and correlates with shorter OS (49). RRM2, the rate-limiting subunit of ribonucleotide reductase, was consistently selected as a top ML feature and drives DNA synthesis, invasion, and angiogenesis across cancers(50). Concurrent with this proliferative activation, downregulation of GPX3 the sole hub gene in the antioxidant category alongside GSTM1/2/3/5 suppresses oxidative defenses, a paradoxically pro-survival adaptation, by permitting a tolerable level of oxidative stress, TNBC cells eliminate the apoptotic triggers that would otherwise constrain proliferation, while avoiding the lethal ROS threshold(51).

The most upregulated gene across all cohorts was not a proliferation driver but CXCL10 (∼4.01 FC), a chemokine downstream of cGAS-STING innate immune sensing. CXCL10/CXCR3 signaling has been shown to maintain immunological dormancy in TNBC, with its blockade accelerating early tumor onset in vivo(52), yet high CXCL10 also predicts response to immune checkpoint blockade and correlates with improved survival after pembrolizumab(53). In metastatic settings, the same axis can trigger emergence of dormant tumor cells from the liver microenvironment(54).

A homeostatic chemokine program CXCL12, CCL21, CX3CL1, CXCL14, CCL14 is consistently downregulated, impairing dendritic cell and cytotoxic T-cell recruitment and weakening antigen-presentation-dependent surveillance(55). Simultaneously, a pro-tumorigenic chemokine subgroup centered on CXCL8 the highest-connectivity hub in the immune co-expression module is amplified, co-expressed tightly with CCL7, CCL18, CCR4, and CCR8 to drive MDSC and regulatory T-cell recruitment(56). CXCR4 upregulation further directs metastatic dissemination toward CXCL12-rich niches such as bone and liver(57). Together, TNBC does not passively fail to generate an immune response it actively silences protective chemokine signals while amplifying immunosuppressive ones. downregulation of FOS and JUN, whose AP-1 complex directly drives IL6 transcription, provides a specific mechanistic basis for the concurrent IL6 suppression observed, illustrating how a single upstream regulatory loss cascades into immune-cytokine silencing(58).

The concerted silencing of ESR1 (∼-4.12), FOXA1 (∼-3.95), ADH1B (∼-4.80), LIFR (∼-3.65), and ACTA2 (∼-3.78) is not a list of independent events in the WGCNA normal tissue network these genes co-inhabit an epithelial-differentiation module that disintegrates in the tumor network, with its genes redistributed across the proliferative, stromal, and metabolic modules.

Importantly, hormonal silencing in TNBC extends well beyond the canonical absence of ESR1 and FOXA1. Canonical estrogen transcriptional targets TFF1, TFF3, AGR2, and GREB1 were consistently downregulated across all 14 cohorts, indicating that ER loss is accompanied by erasure of the broader estrogenic program rather than just receptor silencing(59). Beyond core receptors, membrane-coupled neurohormonal signaling is also coordinately suppressed, adrenergic receptors ADRB1/2, angiotensin receptor AGTR1, and vasopressin receptor AVPR2, along with their downstream effectors GRK3 and ARRB1, were all downregulated suggesting TNBC actively silences GPCR-coupled hormonal signaling rather than compensating for it(60).

FOXA1 is a pioneer transcription factor required for luminal identity; its loss in TNBC is a prerequisite for the dedifferentiated, invasive phenotype, and within TNBC, residual FOXA1 exerts tumor-suppressive function by repressing SOD2 and IL6(61,62). LIFR was the strongest prognostic downregulated marker in the survival analysis (HR = 0.32). As a BC metastasis suppressor operating through the Hippo-YAP pathway, its silencing activates anoikis resistance and invasive transcriptional programs its loss is not a transcriptional bystander but a functional enabler of metastatic competency(63).

TNBC rewires metabolism in two complementary directions. On the downregulated side, ACACB (∼-3.51) loss removes the principal brake on mitochondrial fatty acid oxidation, ACACB produces malonyl-CoA, the allosteric inhibitor of CPT1, so its depletion disinhibits FAO and creates the metabolic flexibility needed for tumor survival under hypoxia and nutrient stress. Low ACACB in TNBC is associated with a median survival of only 2.18 years, and its tumor-suppressive role has been confirmed experimentally(64). On the upregulated side, PGK1 (HR = 3.20) is a HIF-1α transcriptional target that catalyzes the first ATP-generating step of glycolysis and forms a positive feedback loop with HIF-1α to promote invasion through EMT regulation(65).

EMT was the most significantly enriched hallmark among survival-associated hub genes (adj. p = 4.0 × 10-11), driven by collagen isoforms, FAP, POSTN, MMP14, and SDC1. MMP1 (avg. FC ∼3.31) is overexpressed in TNBC tissue, and its knockdown inhibits invasion and migration in vitro(66); its transcriptional activation by RUNX2 directly links ECM remodeling to chemoresistance(67).

Across all five biological programs, the WGCNA module preservation analysis tells a consistent story, TNBC does not invent new transcriptional programs it inherits normal tissue programs and reconfigures them. Nine genes BUB1, CD53, CD86, CTSS, KIF4A, LIPE, PLEK, SLIT3, and TOP2A appear as conserved hub genes in both normal and tumor networks but shift module membership, connecting cell-cycle acceleration, immune modulation, ECM remodeling, and metabolic reprogramming within the tumor.

ANLN and DEPDC1, both network hubs, were the features with the sharpest discriminative thresholds in the Random Forest classifier, maintaining AUC of 0.978–1.0 across three of four external cohorts better generalizability than most single-dataset TNBC classifiers in the literature(68,69).

That said, survival analysis was limited to TCGA-TNBC samples, which underrepresent ethnic and geographic diversity and reflect mostly treatment-naive or surgically resected tumors. All Cox models were univariate, so confounding by stage, treatment, or germline mutation status cannot be excluded. Causal roles for less-studied candidates such as LINC01614, TMEM132A, and GRAMD1C remain to be established experimentally. And while module preservation confirms that tumor programs are structurally derived from normal tissue, the specific upstream regulators driving gene reassignment between modules require chromatin-level data to identify.

## 5. Conclusions

This study provides a reproducible, multi-layered molecular characterization of TNBC built on the convergence of five independent analytical approaches. The genes that appear most consistently across all layers FOXM1, ANLN, DEPDC1, KIF14, EIF4EBP1, ACACB, LIFR, and CXCL10 represent the most evidence-backed candidates for further functional validation and prospective clinical evaluation as biomarkers and therapeutic targets in TNBC.

## 6. List of abbreviations

AUC: Area under the curve
BAM: Binary alignment map
BC: Breast cancer
BL1: Basal-like 1
BL2: Basal-like 2
BRCA: Breast invasive carcinoma
DEG: Differentially expressed gene
ECM: Extracellular matrix
EMT: Epithelial-mesenchymal transition
ENA: European Nucleotide Archive
ER: Estrogen receptor
FAO: Fatty acid oxidation
FDR: False discovery rate
GEO: Gene Expression Omnibus
GRCh38: Genome Reference Consortium Human Build 38
HER2: Human epidermal growth factor receptor 2
HR: Hazard ratio
IMS: Immunomodulatory subtype
KEGG: Kyoto Encyclopedia of Genes and Genomes
MCL: Markov cluster algorithm
MDSC: Myeloid-derived suppressor cell
ML: Machine learning
OS: Overall survival
PPI: Protein-protein interaction
PR: Progesterone receptor
REM: Random-effects model
RNA-seq: RNA sequencing
ROC: Receiver operating characteristic
RRID: Research Resource Identifier
SAM: Sequence alignment map
SRA: Sequence Read Archive
TCGA: The Cancer Genome Atlas
TNBC: Triple-negative breast cancer
TOM: Topological overlap matrix
WGCNA: Weighted gene co-expression network analysis.

## 7. Declarations

Ethics approval and consent to participate

The data used in this study were obtained exclusively from publicly available repositories (ENA, GEO, and TCGA); therefore, ethical approval and consent to participate were not required.

## 8. Consent for publication

Not applicable.

## 9. Availability of data and materials

All datasets analyzed in this study are publicly available from recognized repositories. Raw transcriptomic data for TNBC were obtained from the European Nucleotide Archive (https://www.ebi.ac.uk/ena/) under accession numbers PRJNA486023, PRJEB47208, PRJNA975550, PRJNA227137, and PRJNA450481, and from the Gene Expression Omnibus (https://www.ncbi.nlm.nih.gov/geo/) under accession numbers GSE113865, GSE36295, GSE37751, GSE38959, GSE45827, GSE57297, GSE65194, and GSE76250. TCGA RNA-seq data for TNBC were accessed via the Genomic Data Commons Data Portal (https://portal.gdc.cancer.gov/). Reference genome annotation files (GRCh38/hg38) were obtained from the GENCODE/Ensembl database (https://www.gencodegenes.org/). All accession numbers and dataset details are listed in Table 1.

## 12. Authors’ contributions

SS collected data, performed transcriptome and network analysis, visualization and interpretation and wrote the main draft. TA contributed to manuscript writing. VS designed and supervised the project, performed meta-analysis and ML model training, and confirmed all data analysis, revised and approved the final manuscript. AS/PM provided critical advice on the manuscript and revised it. ET contributed to transcriptome and statistical analysis and revised the final manuscript. ZN performed survival analysis.

## 13. Acknowledgements

The results published here are in part based upon data generated by the TCGA Research Network: https://www.cancer.gov/tcga. The authors gratefully acknowledge Pierre Klemmer for his valuable contributions and assistance. We thank the researchers and institutions who deposited their transcriptomic datasets into public repositories and the developers of the open-source bioinformatics tools used in this study.

## 14. Authors’ information

Sara Salesi, Tara Adellrastgoo, Zahra Nayeri, and Vahid Shariati are affiliated with the National Institute of Genetic Engineering and Biotechnology, Iran. Sara Salesi and Alexander Skupin and Patrick May are affiliated with Luxembourg Centre for Systems Biomedicine, University of Luxembourg. Elahe Tavakol is affiliated with Shiraz University, Iran.

Sara Salesi, Tara Adellrastgoo, Elahe Tavakol, Alexander Skupin, Zahra Nayeri, Patrick May, Vahid Shariati

## 17. Supplementary information

**Supplementary Table T1** contains the curated network and pathway data underlying the multi-criteria gene prioritization strategy, including genes assigned to Immune Network, Proliferation Network, Death Network, Stromal-Angiogenic Network, and Metabolic Network, along with their associated enriched pathways (334 genes × 12 annotation columns).

**Supplementary Table T2** summarizes the biological roles and clinical associations of the co-expression modules identified by WGCNA in both normal breast tissue and TNBC samples, with module-trait correlation scores and preservation statistics.

**Supplementary Table T3** reports the network topology metrics (degree, closeness centrality, betweenness centrality, stress centrality, and merged centrality) for the top 20% most connected hub genes in the protein-protein interaction network (391 genes).

**Supplementary Table T4** presents the univariate Cox regression and survival analysis results for all concordant meta-genes, including hazard ratios, 95% confidence intervals, p-values, and log-rank test statistics from Kaplan-Meier analysis in TCGA-TNBC samples (2,085 genes).

**Supplementary Figures F1** Overlap of differentially expressed genes across 14 independent TNBC transcriptomic datasets (TCGA, GEO and SRA/ENA cohorts)

