## Supplementary for "Integrative Transcriptomic Meta-Analysis, Co-Expression Network Modeling, and Machine Learning Identify Core Drivers and Biomarkers in Triple-Negative Breast Cancer"

**Supplementary Figures F1** Overlap of differentially expressed genes across 14 independent TNBC transcriptomic datasets (TCGA, GEO and SRA/ENA cohorts)

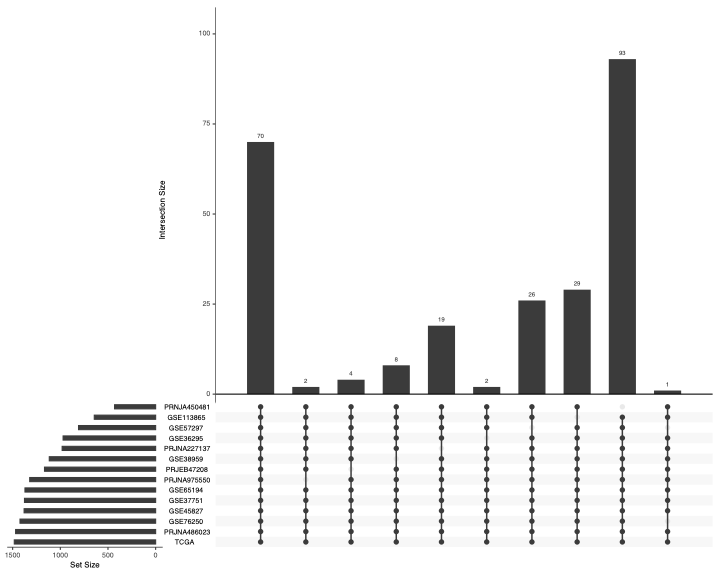
